# Who carries the risk of going first? A qualitative analysis of barriers to adopting manufacturing innovation in biomanufacturing

**DOI:** 10.64898/2026.12.15.773598

**Authors:** Christian J. Suojanen, Vicki Brannock, Sapna Wolf, Prashanth Asuri

**Affiliations:** Broadreach Global, Miami, FL, USA; Biocom Institute, San Diego, CA, USA; Department of Bioengineering, Santa Clara University, Santa Clara, CA, USA

**Keywords:** biomanufacturing, technology adoption, cell and gene therapy, regulatory science, advanced manufacturing, risk allocation

## Abstract

**Background:** Manufacturing technologies that could lower the cost of biologics and cell and gene therapies, and widen patient access, already exist, yet the industry adopts them slowly. We examined how stakeholders across the biomanufacturing value chain explain that delay, and how their accounts align with current regulatory mechanisms for recognizing manufacturing technologies.

**Methods:** We analyzed discussions from Biomanufacturing NEXT, a two-day invitational roundtable of about 50 leaders from industry, contract manufacturing, technology development, investment, academia and workforce organizations, held at Santa Clara University in July 2024. We combined a thematic synthesis of session transcripts with a risk-allocation analysis that maps each barrier to the party that bears its risk, and a gap analysis of FDA and European Union mechanisms.

**Results:** Six barrier themes and four enabler themes emerged. Participants rarely described missing technology; they described an adoption problem in which the first adopter carries regulatory, operational and organizational risk while the benefits of success spread across the field. Existing regulatory routes favor firms that already hold an approved product or can fund a data package alone, and we could not identify a mechanism that clearly addresses a manufacturing process shared by many small developers.

**Conclusions:** Barriers to adopting manufacturing innovation turn on who carries the risk of going first, more than on technology or willingness. We identify near-term actions, including organizational readiness assessment and implementation planning, and recommend a narrow, time-limited scoping effort to assess the regulatory, legal, organizational and economic feasibility of a shared approach.

## 1. Introduction

Biomanufacturing makes some of the most sophisticated products in medicine, yet much of it relies on methods that look dated. Many biologics still come from processes designed decades ago, and autologous cell therapies, among the newest and most promising products, often come from hand-run cleanroom processes, one patient at a time (Dias et al., 2024; Odum, 2023). Technologies that could make these products faster, more cheaply and more consistently already exist. Much of that technology has not been adopted.

The cost of that gap is easiest to see in cell therapy. Kymriah launched in the United States in 2017 at $475,000 and Yescarta at $373,000 (Pulice & Schulman, 2026), and German launch prices for six approved CAR-T products ranged from €282,000 to €420,000 (Cullen & Owens-Smith, 2024). A published cost-of-goods model put the base-case manufacturing cost of one autologous dose at about $58,000 (Spink & Steinsapir, 2018), and a 2024 review reports more than 200 labor hours per batch, with labor accounting for 71% of batch production cost (Dias et al., 2024). Manual, patient-by-patient manufacturing is expensive in exactly the way that automation and process innovation aim to address.

Cost also shapes access. In rare and ultra-rare disease, small patient populations leave little volume over which to spread development and manufacturing cost (Barrett et al., 2025; Garrison et al., 2023). In Europe, bluebird bio withdrew its gene therapy Zynteglo from Germany in 2021 after failing to agree on a price, then wound down its European operations and withdrew both Zynteglo and Skysona (bluebird bio, 2022; Dunleavy, 2021; Global Genes, 2021). The company cited pricing and reimbursement, not manufacturing cost. Prices for advanced therapy medicinal products, however, rest mainly on manufacturing cost, market size and cost-utility (Abou-El-Enein et al., 2016); manufacturing innovation can lower the cost of producing these therapies (Kliegman et al., 2024), and price is the main driver of whether CAR-T therapies meet cost-effectiveness thresholds (Patel et al., 2026). A lower cost of goods therefore makes a lower, more reimbursable price viable.

The adoption gap is well documented. A U.S. Government Accountability Office review found that stakeholders largely agreed that regulatory challenges contribute to slow adoption of advanced manufacturing (U.S. Government Accountability Office [GAO], 2023), and the U.S. Food and Drug Administration’s own strategy document acknowledges barriers, some of which lie outside the agency’s control (Duke-Margolis Center for Health Policy, 2023; U.S. Food and Drug Administration [FDA], 2025). Industry surveys show a persistent gap between stated intentions to adopt technologies such as continuous bioprocessing and actual implementation, with contract development and manufacturing organizations (CDMOs) testing new platforms more often than in-house facilities (BioPlan Associates, 2025). These findings sit uneasily with a long-held regulatory vision of an agile, flexible manufacturing sector (Yu & Kopcha, 2017), and with national strategies that treat biomanufacturing as a strategic priority (Exec. Order No. 14081, 2022; National Security Commission on Emerging Biotechnology, 2025).

Diffusion theory offers a starting point. Adoption depends on an innovation’s relative advantage, compatibility, complexity, trialability and observability (Rogers, 2003), and in organizations it depends as much on structure, readiness and linkages as on the innovation itself (Greenhalgh et al., 2004). Manufacturing process innovations in a regulated industry score poorly on trialability and observability: a sponsor cannot easily try a new process without regulatory consequences, and competitors rarely see the results. The strategy literature adds a further consideration. First movers can gain an advantage, but followers can also free-ride on a pioneer’s investment and benefit from the uncertainty the pioneer resolves (Lieberman & Montgomery, 1988). Where the cost of resolving uncertainty falls on the first adopter and the benefit reaches everyone who follows, waiting becomes rational.

Prior work has examined adoption from industry and regulatory perspectives (Schaefer et al., 2023; Srai et al., 2024), but few studies capture how the parties who must adopt manufacturing technology explain the delay in their own words, across the value chain. This paper draws on Biomanufacturing NEXT, a roundtable convened in July 2024 at Santa Clara University, which also produced a companion paper on workforce development (Suojanen et al., 2026). We aimed to identify adoption barriers from the stakeholders who face them, to translate those barriers into strategies that shift who carries the risk, and to assess how far current FDA and European Union mechanisms address them. The Methods section describes the roundtable and our synthesis. The Results section presents barrier and enabler themes, a risk-allocation synthesis and a regulatory gap analysis. The Discussion places these findings in the adoption literature, and the Conclusions set out our recommendations.

## 2. Methods

### 2.1 Setting and participants

Biomanufacturing NEXT was a two-day invitational roundtable held in July 2024 at the Locatelli Center, Santa Clara University. Santa Clara University’s Healthcare Innovation and Design Program hosted the event, Broadreach Global convened it, and the National Institute for Innovation in Manufacturing Biopharmaceuticals (NIIMBL) and Biocom Institute served as partners. The organizers designed the event as a structured expert dialogue rather than a conference.

The organizing team recruited approximately 50 participants through advisory-board nominations, NIIMBL and university networks, and direct outreach. Participants included senior leaders from biopharmaceutical and biotechnology companies, founders and executives of early-stage companies, CDMO professionals, equipment and technology providers, investors and strategic consultants, academic and community college educators, and representatives of workforce and economic development organizations. We describe this mix by broad category only and attribute remarks by broad role, to protect participants’ anonymity.

### 2.2 Data capture

The roundtable spanned one half-day and one full day, with sessions on workforce development; innovation ecosystems and scaling; cutting-edge manufacturing technologies; artificial intelligence and digital manufacturing; financing and partnerships; and stakeholder synthesis. Each session opened with brief framing remarks and moved to open discussion, guided by orienting questions on current challenges, opportunities, best practices and the need for new partnerships. The organizers recorded and transcribed all sessions, and two bioengineering graduate students took notes in real time on themes, points of consensus and areas of divergence.

### 2.3 Analysis and synthesis

We moved from transcripts to findings in four stages. First, the moderator (CJS) reviewed the transcripts, corrected transcription errors against the recordings (for example, technical terms such as serotype and capsid), divided the material session by session, and identified speakers where possible from the recordings and the participant list. The graduate students’ real-time notes served as a cross-check on this record. Second, CJS organized the material into a first draft of the companion workforce paper (Suojanen et al., 2026), which we checked with many of the speakers, including everyone quoted. Third, CJS repeated this process for the adoption of manufacturing innovation, organizing the material into barriers and enablers and flagging quotes for speaker approval. Fourth, PA and SW restructured that draft into themes, interpreting them through diffusion-of-innovation theory (Greenhalgh et al., 2004; Rogers, 2003), and added the literature and the regulatory review. In that stage, we mapped each barrier to the party that bears its risk, the mechanism that could shift that risk, and the actors who could put that mechanism in place, adapting strategy-matrix methods (Weihrich, 1982) in the way a recent analysis of a single participatory workshop did (Lee et al., 2026). For the regulatory review, we examined FDA and European Union guidance, legislation, program pages and announcements on the recognition of manufacturing technologies, current to December 2026. These covered FDA’s Advanced Manufacturing Technologies and Platform Technology designations, its early-engagement programs (the Emerging Technology Program, the CBER Advanced Technologies Team and the PreCheck pilot), FDA master files, the EMA Quality Innovation Group and the EU pharmaceutical package. We verified each claim against primary sources where available, and treated company and industry-association materials as claims or advocacy rather than independent evidence. We used the moderator’s own remarks only where another participant raised the same point or the literature supports it.

### 2.4 Rigor and reflexivity

All authors reviewed the themes and the synthesis and resolved differences through discussion. Speakers confirmed and approved their quoted passages, and we removed identifying details before posting. One author moderated the roundtable and organized the first-pass material; two authors who did not moderate restructured it into themes, which offered a partial check on the moderator’s framing. The authors’ institutions hosted or partnered in the event, and one author co-authored an industry-association report that we cite (Murray et al., 2024). We note these roles so that readers can weigh our interpretation accordingly.

### 2.5 Ethical considerations

The roundtable ran as a participatory professional convening, not a formal research study. Participation was voluntary, attendees knew the sessions were recorded for note-taking, and speakers approved the quotes we use. The paper reports remarks by broad role only and contains no identifying information.

## 3. Results

### 3.1 Overview

Across sessions, participants rarely described missing technology. They described an adoption problem. As one industry participant put it, “when it comes to innovation, nobody wants to go first,” and “nobody really is going to make a move until they feel pain.” The same participant placed manufacturing at the bottom of the hierarchy of drug-development risks, receiving “the least priority until you really have the situation that hurts.” A participant also described a process that could rescue batches routinely lost to incomplete glycosylation, only to hear that cost of goods made up about 5% of the selling price, so the improvement did not justify the disruption. Six barrier themes and four enabler themes emerged from the discussions.

### 3.2 Barrier themes

#### Theme 1: The process is the product, and change needs proof

Participants explained that a sponsor cannot simply swap a manufacturing process. To adopt a new one, “you have to be able to show … comparable product” that is “not going to create a surprise in the clinic,” and CDMOs spend “the lion’s share” of their effort replicating “the recipes that the companies bring.” Timing compounds the problem. In development, “the speed is very important” and “time is more valuable than a few dollars”; only “once the drug gets into phase three” does cost of goods become important, and by then the process is largely set. One industry participant summarized the split as “speed in development and then cost in commercial manufacture,” and another admitted that the industry is “afraid to push the envelope with the regulators” because it “doesn’t make economic sense to take that risk.” The moderator framed the root cause as uncertainty rather than risk. An industry-association white paper describes how regulatory uncertainty deters manufacturing investment (European Confederation of Pharmaceutical Entrepreneurs [EUCOPE], 2025), and one author’s prior work, based on interviews with European investors, reached a similar conclusion: “uncertainty increases risk” (Murray et al., 2024). Regulatory expectations for comparability after manufacturing changes (FDA, 2005, 2021, 2023a) explain why the burden of proof falls on the adopter.

#### Theme 2: Small vendors face a trust test that incumbents do not

Technology developers described buyers who doubt that small suppliers will last long enough to matter and who default to established products, because “no one gets fired by buying” the market leader. One developer acknowledged hearing the same reasoning in their own voice: “I’m part of the problem as well.” Participants asked for “some type of pathway … that enables new entrants,” and one urged vendors to pair their value proposition with “a really deep understanding of the friction points for market adoption.” Working with several large partners at once can stall progress, because the partners “would have to argue between themselves”; participants proposed a “standard template … collective mechanism” for early-adopter partnerships so that vendors are not “knocking their heads against the same brick wall.” Supplier qualification for validated materials makes switching costly once a process is locked (BioPhorum, 2021; FDA, 2021).

#### Theme 3: Capital favors therapeutics over the tools that make them

Technology developers reported that investors declined to fund manufacturing platforms “unless you’re doing therapeutics,” and that only around 2020 did manufacturing technologies suddenly become “hot.” In hindsight, one said, the company “should have licensed out” its technology. A participant from the startup investment and advisory side advised founders to “know where you live,” meaning how their segment is capitalized, observed that “very, very few” CDMOs have been venture-backed, and noted that deals now take six to eight months rather than three to five. Interviews with European investors point in the same direction, linking unpredictable regulation to higher perceived risk (Murray et al., 2024). Recent funding data describe a more selective, concentrated venture market, in which biopharma therapeutics and platform companies drew about half of the roughly $50 billion invested in healthcare and life sciences in 2025 (Harutyunyan, 2026).

#### Theme 4: Pilots work, then fail to scale

Participants described grassroots innovation as “very good at bringing new tools” to proof of concept, but “the challenge was scaling.” Organizations accumulate many pilots with no common way to compare them, and users resist systems imposed on them, so adoption works better when users pull a prototype than when leaders push it. Enthusiasm also fades: teams can “get people really excited for a year,” but by 18 to 24 months the question becomes “where’s the money?”, and executive incentives and business-unit budgets decide the outcome. One participant observed that many organizational vision statements mention innovation, “but none describes what innovation is or how to get it,” a gap that industry surveys also report (Minero & Kuger, 2024). These observations suggest a distinction between demonstrating the technical viability of an innovation and establishing the organizational conditions necessary for its implementation at scale.

#### Theme 5: The sponsor owns the process

A CDMO perspective exposed a structural gap. Contract manufacturers can host technology showcases, but “anything that becomes product or process specific, we can’t do it. It’s a customer’s process.” Tool builders therefore cannot test their technology in a CDMO suite without a customer, and customers will not go first. CDMOs invest readily in their own platforms (BioPlan Associates, 2025), but that investment does not reach changes inside a sponsor’s process (World Health Organization [WHO], 2022).

#### Theme 6: Culture, incentives and inertia

Several participants described the sector as cautious by design. An industry participant called biopharmaceutical manufacturing “just really risk averse,” and a participant from education and training observed that “we don’t embrace risk-based thinking. FDA encourages … but as an industry, we don’t,” adding that change often comes with the next generation. FDA guidance does promote risk-based approaches to quality management (FDA, 2023c). Organizational incentives may reinforce this caution: decision-makers bear the immediate consequences of unsuccessful adoption, while the financial and operational benefits may emerge over longer periods or accrue elsewhere in the organization, as the remarks on business-unit budgets in Theme 4 suggest (Minero & Kuger, 2024).

### 3.3 Enabler themes

Participants also described approaches that already work. The first is testbeds and pre-competitive collaboration. When the moderator asked whether many gene therapy developers could share the risk of adopting a better process, an industry participant answered, “That’s what NIIMBL is,” describing testbeds that encourage “collaboration in the pre-competitive space,” with the goal “not to have 16 of these.” A participant from education and training added that “if you had sort of a standard platform, then multiple companies can plug and play” (BioPhorum, 2021; National Institute for Innovation in Manufacturing Biopharmaceuticals, n.d.; Srai et al., 2024). The second is early customer partnership: a participant who advises early-stage companies urged founders to “make your first customer your partner” and to “tell the big company how much money they will make.” The third is accessible licensing: the same participant recalled a broad, non-exclusive approach to licensing antibody patents, after which “suddenly the modality was open for business” (Waltz, 2009). The fourth comes from adjacent sectors: the same participant observed that bio-industrial manufacturing adopts new technology earlier than biopharmaceutical manufacturing, because cost drives it and its cycles are shorter, while biopharmaceutical firms hold back “for good reason” (Manzano & Canals, 2022). Participants also offered a design rule for any collaborative effort: “the probability of success … is inversely proportional to how many people you have at the table.”

### 3.4 Risk-allocation synthesis

Taken together, the barriers concern who carries risk more than they concern technology. The adopter carries regulatory, clinical and internal accountability risk; the technology developer carries credibility risk; and the investor carries capital risk. Within the adopting organization, the authority to select and approve an innovation may reside with different stakeholders from those accountable for its implementation and operational performance. This misalignment can create additional barriers to adoption even when the external risks have been reduced. Each party’s caution is rational given its incentives, and together these positions produce a stalemate. Table 1 maps each barrier to the party that bears its risk and to mechanisms that could shift it, and Figure 1 shows the overall pattern: risk concentrates on individual parties, while the benefits of a successful first adoption spread to later adopters, suppliers and patients. In our view, the useful question is how to change who carries the risk, and how much, rather than how to persuade any one party to be braver.

**Figure 1.**
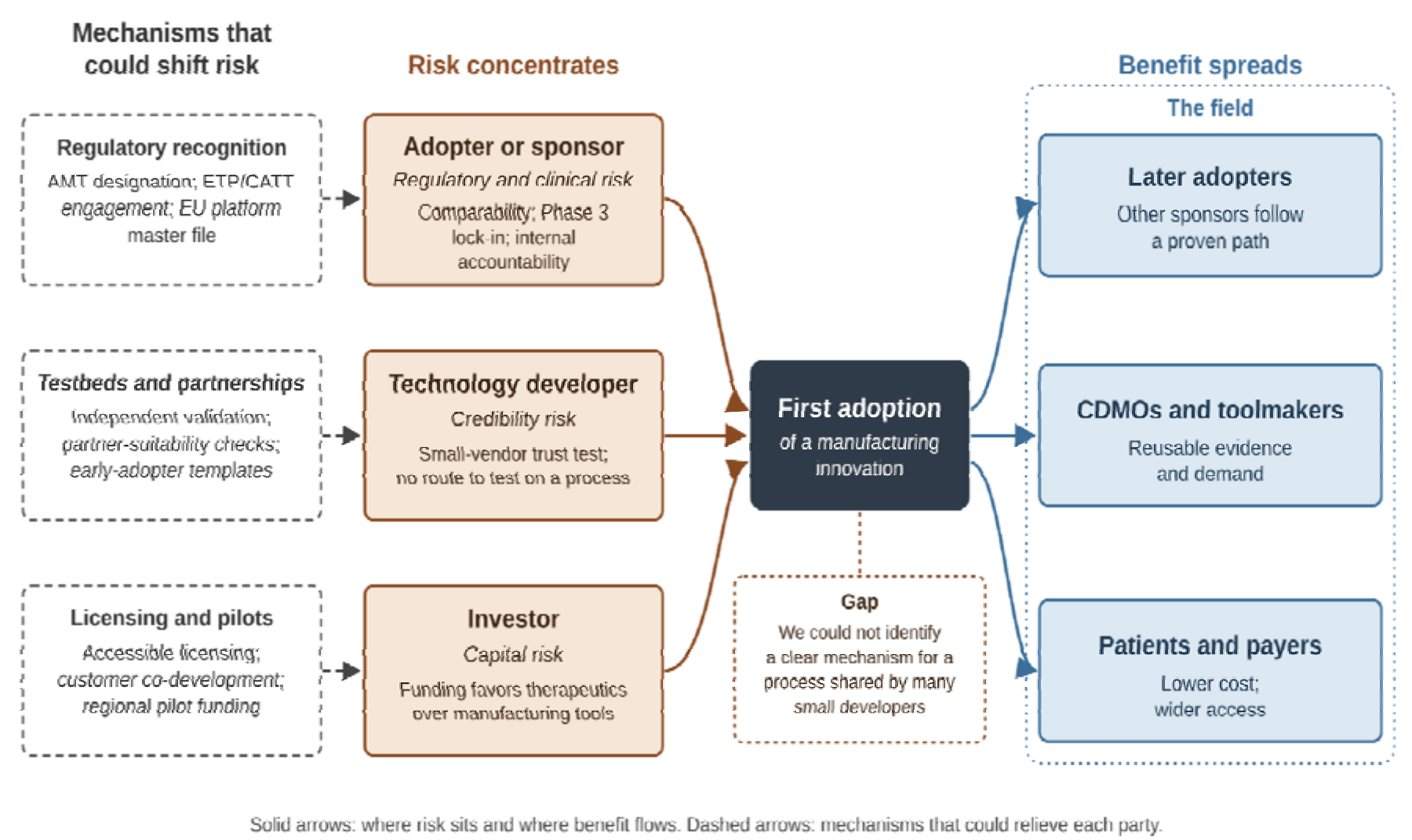
Where risk falls in adopting manufacturing innovation. Each party to a first adoption carries a distinct risk, while the benefits of success spread across the field. Existing mechanisms (left) could relieve each party, but we could not identify a clear mechanism that addresses a manufacturing process shared by many small developers.

**Table 1.**
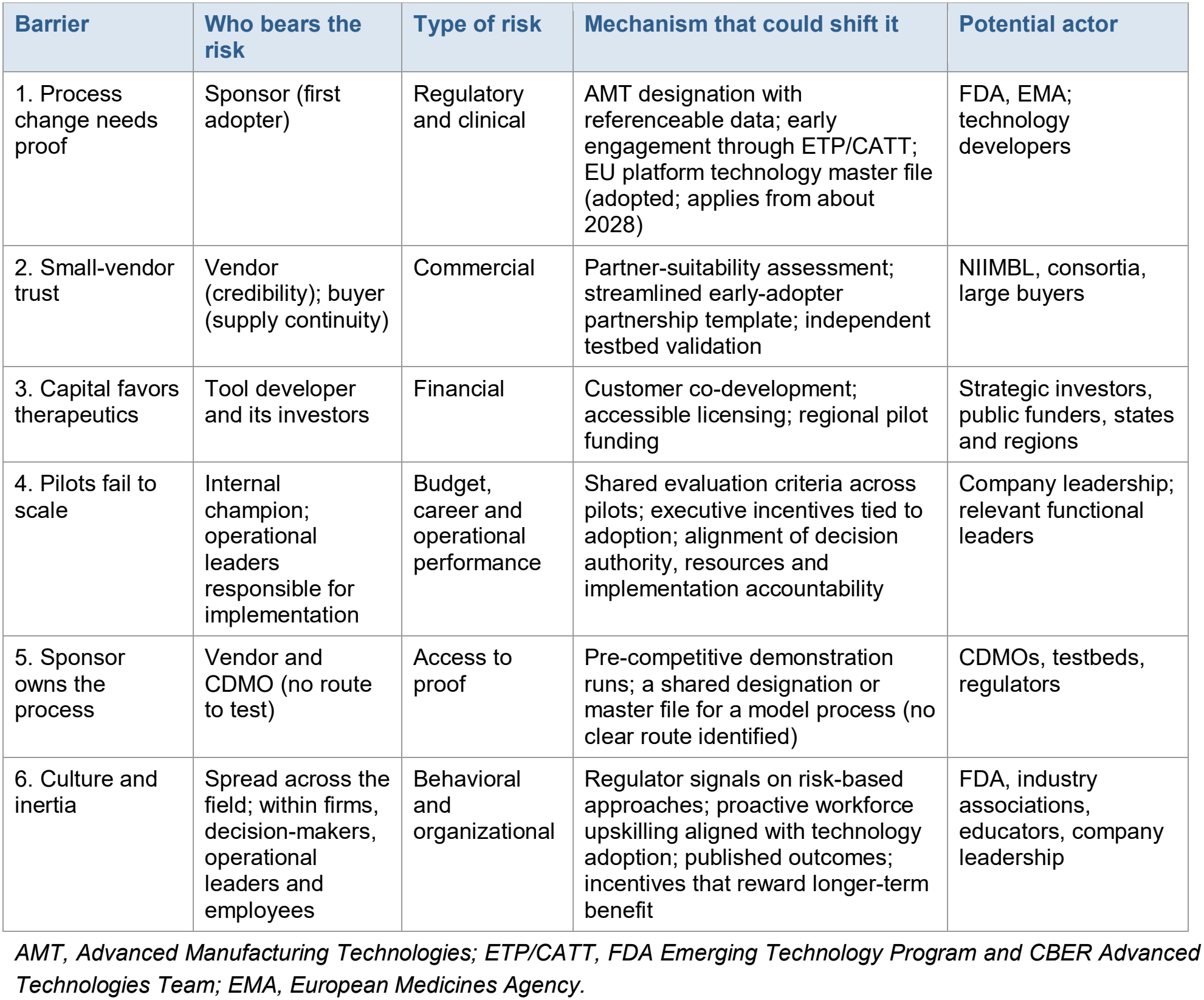
Risk allocation: who bears the risk of each barrier, and what could shift it.

### 3.5 Regulatory gap analysis

Participants saw regulatory recognition as one way to move risk off the first adopter. Participants noted that once FDA has reviewed and designated a production technology, a customer “will know that this technology has been looked at by the FDA,” so adoption “becomes much easier,” particularly for a CDMO “looking at a large number of drugs.”

In the United States, FDA offers four routes that bear on adoption. CDER’s Emerging Technology Program and CBER’s Advanced Technologies Team give companies early, non-binding engagement on novel manufacturing approaches, but produce no recognition that other companies can rely on (FDA, 2025). The Platform Technology Designation lets a sponsor apply a designated platform across products, but only once that platform already sits in an approved or licensed product, and the guidance remained in draft at our last check (FDA, 2024b). The Advanced Manufacturing Technologies designation comes closest to what participants described: a drug applicant, a contract manufacturer or a technology developer can request it independently of any application, and others can reference the designated technology’s data in the same context of use (FDA, 2024a). One technology provider states that it received such a designation from CBER in April 2025 (Cellares, 2025). The PreCheck pilot moves FDA engagement earlier for new domestic facilities, but its first cohort included only seven companies (FDA, 2026). Each of these routes assumes a single holder with the resources to build the data package. FDA master files allow a different kind of sharing: a holder, such as a supplier, can file confidential manufacturing information that applicants then reference with the holder’s letter of authorization (Drug Master Files, 2025; FDA, 2019). A master file is neither approved nor disapproved, however, and FDA reviews its contents only within each application that references it. Master files therefore let sponsors share information, but not a regulatory finding that others can rely on. We could not identify a mechanism that clearly addresses a shared manufacturing process used by multiple small developers. Existing pathways might accommodate such an approach, but that remains to be tested with regulators.

Europe has begun to build comparable pieces. The European Medicines Agency’s Quality Innovation Group, formed in 2022, reviews innovative manufacturing technologies at stakeholders’ request, but in an advisory capacity only (EMA, 2022). The EU pharmaceutical package codifies a platform technology master file: a common dataset, which a third party may own, certified by the EMA, that applicants can reference across products using the same technology, with responsibility remaining with the marketing authorization holder (European Parliament & Council of the European Union, 2026a, Art. 28). A similar concept already exists for veterinary vaccines (EMA, 2021), and the package adds a master file for raw materials (EUCOPE, 2025). The Council adopted the package in September 2026 and Parliament in November 2026; it was published in the Official Journal on 3 December 2026 as Regulation (EU) 2026/2648 and Directive (EU) 2026/2649, and most of its rules will apply about two years after entry into force (European Parliament & Council of the European Union, 2026a, 2026b). The package leaves to later EMA guidelines how other applicants would gain access to a master file they do not own. In our view, the master file comes closer than any U.S. mechanism to a shared regulatory resource, but the question of who would build and fund one for a shared process remains open in both jurisdictions.

### 3.6 Recommendations and prioritization

Table 2 links each barrier to a recommendation and a near-term action. Several near-term actions draw directly on participants’ proposals: an initial assessment of partner suitability, including complementary capabilities, aligned incentives and capacity to collaborate; streamlined early-adopter partnership templates; accessible, non-exclusive licensing terms; and early regulator engagement. Table 3 organizes these and longer-term strategies by leverage and time horizon, following the format of the companion workforce paper (Suojanen et al., 2026). Strategies in the high-leverage, near-term quadrant require no new policy and can begin within existing structures. These include the scoping group, early regulator engagement, partner-suitability assessments, streamlined templates, and organizational readiness assessment and implementation planning, which covers workforce capability assessment, early employee engagement and technology-specific upskilling. High-leverage, longer-term strategies, such as a recognized route for a shared process and alignment between U.S. and EU master-file approaches, depend on regulators and sustained coordination. Quick wins such as model licensing terms and public reporting of adoption outcomes build visibility at low cost, while regional piloting schemes, investor education and longer-term workforce pipeline development fit best within established public–private partnerships.

**Table 2.** Barrier-to-recommendation matrix.

| **Barrier** | **Recommendation** | **Near-term action** |
|---|---|---|
| 1. Process change needs proof | Bring regulators into early discussions; test whether a shared designation route is feasible | Map AMT eligibility for a process shared by several sponsors |
| 2. Small-vendor trust | Partner-suitability assessment; streamlined early-adopter partnership template | Assess partner suitability, then draft a streamlined template through a pre-competitive body |
| 3. Capital favors therapeutics | Accessible, non-exclusive licensing; regional piloting schemes | Develop model licensing terms; scope a low-cost regional pilot |
| 4. Pilots fail to scale | Shared evaluation criteria for internal pilots; alignment of decision authority, resource commitments and implementation accountability | Develop a common evaluation framework that addresses both technical viability and organizational readiness, including criteria for progressing from pilot to implementation |
| 5. Sponsor owns the process | Pre-competitive demonstration runs on model processes; start narrow | Select one vector, cell system or process step for a first test |
| 6. Culture and inertia | Align incentives with longer-term benefit; integrate workforce upskilling and employee engagement into technology evaluation and implementation planning; report adoption outcomes, including negative ones | Publish outcomes of adoption efforts; assess workforce capability requirements, engage employees and initiate targeted upskilling before technology deployment; leverage existing workforce programs (companion paper) |

**Table 3.** Prioritization of strategies by leverage and time horizon.

|  | **Near-term (1–2 years)** | **Longer-term (3+ years)** |
|---|---|---|
| **High leverage** | *Act first:* time-limited scoping group; early regulator engagement; partner-suitability assessment; streamlined early-adopter partnership template; organizational readiness assessment and implementation planning, including workforce capability assessment, early employee engagement and technology-specific upskilling | *Build toward:* a recognized route for a process shared by many sponsors; pre-competitive demonstration runs on model processes; EU–US alignment on master files |
| **Lower leverage** | *Quick wins:* model licensing terms; public reporting of adoption outcomes | *Invest with partners:* regional piloting schemes; investor education on tools and platforms; longer-term workforce pipeline development |

*Leverage assessments reflect the authors’ judgment based on roundtable discussions. Sequencing will vary with local conditions and available resources.*

## 4. Discussion

### 4.1 Interpretation and implications

The roundtable’s central message is that adoption of manufacturing innovation stalls less because technology is missing or people are unwilling than because the risk of going first falls on one party while the benefit reaches many. This is a familiar pattern: when a pioneer’s investment produces knowledge that others can use, the pioneer captures only part of the value it creates, and each party waits for another to move (Arrow, 1962; Davis et al., 2021; Olson, 1965; Organisation for Economic Co-operation and Development [OECD], 2023). Process innovations in regulated manufacturing fit the pattern closely, because their trialability and observability are low (Rogers, 2003) and because the uncertainty a pioneer resolves benefits those who follow (Lieberman & Montgomery, 1988). The ordinary risk of bringing an innovation to market also differs from the additional validation, regulatory and operational burdens of first adoption, which can create structural barriers to manufacturing innovation; government reviews document the regulatory side of these burdens (GAO, 2023).

Our findings extend this logic inside organizations. Late engagement of critical functions can shift implementation risks to stakeholders with limited influence over technology selection, and effective adoption requires appropriate expertise, authority and accountability at key decision points (Cook et al., 2026). Participants’ accounts of pilots that fail to scale, and of decision-makers who bear short-term consequences for long-term benefits, suggest that structural barriers operate within firms as well as between them.

Perceived and actual regulatory risk may also differ, although the available evidence supports only a hypothesis. An FDA self-audit of the six approved applications that used continuous manufacturing for immediate-release solid oral drugs, compared with 134 batch applications, found no substantial regulatory barriers: all were approved in the first review cycle and reached the market sooner, although they drew more process-related inspection observations (Fisher et al., 2022). Because the audit examined only approved small-molecule applications, it cannot show what deterred other firms from filing, it does not address biologics or cell and gene therapy, and its faster approval times partly reflect the Breakthrough Therapy designation that several applicants held. Continuous manufacturing offers a broader parallel: its adoption faced the same combination of workforce gaps, regulatory uncertainty and start-up costs (Grasa Mannino, 2023), and harmonized guidance followed adoption pressure (FDA, 2023b). We therefore propose, as a hypothesis for future work, that perceived regulatory risk may exceed actual risk in some manufacturing contexts. If it does, better evidence about regulatory outcomes could itself shift behavior.

Our findings also qualify industry survey data showing that CDMOs lead in testing new platforms (BioPlan Associates, 2025). The two accounts fit together if CDMOs invest in their own platform technologies but cannot change a process that belongs to a sponsor, which is the gap participants described. Evidence on the economics of automation shows a similar tension. One technology provider has stated that automation could cut cell therapy manufacturing cost by more than 60% (Tomtishen, 2023), while an independent cost model found reductions of 23% to 30% compared with manual processing, alongside larger gains in throughput (McCoy et al., 2020; Moutsatsou et al., 2019). The two figures rest on different cost bases, since the independent model examined a single seven-day autologous process, so they are not directly comparable. Even so, that spread illustrates the evidence problem a first adopter faces: it must commit before anyone has shown, in a comparable setting, which figure holds.

Other recent industry convenings have reached similar structural conclusions (Paley & Mason, 2026). Our contribution lies in framing the problem as one of risk allocation and in identifying what appears to be a gap: we could not find a clear route for a process shared by many developers. Any such route will likely need to start narrow. In gene therapy, participants noted that nearly every sponsor runs a different process, and that a designation for adeno-associated virus (AAV) manufacturing might be “relatively limited to … maybe one capsid, one kind of serotype.” AAV serotypes differ in tropism and in how well they are produced in different cell systems (Khaparde et al., 2025; Leibiger et al., 2024), and engineered capsids add further variation. A shared process should therefore begin with one vector, one cell system or one process step, and grow if it works. In Europe, the move toward shared master files suggests that regulators have begun to address the coordination problem for technologies; whether Europe also needs a structure for processes shared by many developers remains an open question.

These findings carry practical implications for each party. For sponsors, the main lever lies in decisions made before Phase 3: evaluating manufacturing options while the process can still change, and involving quality, regulatory and manufacturing functions early enough to shape technology choices. For CDMOs and technology developers, independent testbed data, partner-suitability assessments and clear early-adopter terms can lower the credibility risk that small vendors face. For investors, the gap between the value that manufacturing technology creates for the field and the value any single company can capture favors licensing-based and partnership-based business models over capital-intensive ones. For regulators, the AMT designation already lets a technology developer hold recognition that others can reference; clarifying whether, and how, that route could serve a process used by several sponsors would address the gap we identify directly. For public–private bodies such as NIIMBL, the opportunity lies in convening small groups around a narrow, shared problem rather than broad consortia.

Finally, adopting new technology requires people trained to run it (Hopewell et al., 2024; Lavrynenko et al., 2018). Research on technology investment emphasizes the importance of complementary organizational and human capital investments in realizing economic value (Brynjolfsson & Hitt, 2000), while continuous workplace learning can help manufacturers develop the capabilities required by emerging technologies (Rangraz & Pareto, 2021). Workforce readiness extends beyond technical proficiency to employee acceptance, with anticipated performance benefits, perceived ease of use and perceived organizational readiness influencing employees’ intentions to use new manufacturing technology (Haynes et al., 2024). Engaging employees during technology evaluation can help identify potential barriers and allow time to develop specialized capabilities before implementation. We therefore propose incorporating workforce capability assessment, early employee engagement and technology-specific upskilling into organizational readiness assessment and implementation planning. This complements the longer-term workforce development and cross-sector coordination strategies addressed in the companion paper (Suojanen et al., 2026).

### 4.2 Limitations

Several limitations apply. Our findings come from a single roundtable and represent a snapshot of stakeholder views rather than systematically collected data. Participants came from established networks and may reflect the perspectives of larger organizations and incumbent firms more than those of very small developers. No regulators, payers or patients took part. Participants’ accounts of regulatory risk therefore reflect industry perceptions, which may differ from regulators’ own view, and our discussion of pricing and access lacks the perspective of those who pay for and receive these therapies. Two years separate the roundtable from this paper; we updated the regulatory analysis to December 2026, but participants’ views may have shifted. One author moderated the sessions and shaped the questions, and group discussion may favor senior voices. The automated transcripts contained frequent errors, particularly in technical terms; we corrected them against the recordings and the note-takers’ records, but some wording may still differ from what speakers said. We also reconstructed some speaker attributions after the event to seek quote approvals; speakers approved every quote we use. Most participants worked in the United States, and regulatory and market conditions differ across regions, so our findings should be adapted rather than adopted wholesale elsewhere. Finally, our findings are qualitative, and the company cost claims we cite remain unverified.

## 5. Conclusions and recommendations

Biomanufacturing NEXT produced a consistent diagnosis. Manufacturing innovation stalls because the risk of going first falls on one party, the benefit reaches many, and the structures that could spread the risk, such as regulator-recognized technologies, pre-competitive testbeds and accessible licensing, mostly serve those who are already large or already successful. Four conclusions follow. First, adoption is an access question as well as a cost question, and the stakes are highest in rare disease, where a program may only become viable with a lower cost of goods. Second, the barriers are structural, operating both between organizations and within them, so the answer lies in changing who carries the risk. Third, existing tools favor established firms, and we could not identify a mechanism that yet lets many small developers share one regulatory result. Fourth, any shared approach should start narrow, because small, focused groups are more likely to finish. Within firms, organizational readiness and technology-specific workforce upskilling offer near-term ways to reduce the risk of going first.

We recommend a time-limited scoping group, with regulators involved from the start, to address four questions: which single process or technology is common enough to be worth sharing; which regulatory pathway could fit a process used by many sponsors, and who would hold and reference it; what legal structure, including intellectual property and competition law, would allow competitors to work on it together; and what organizational and economic arrangements, including organizational readiness, funding, resource commitments, governance and accountability, would be necessary to support the development and implementation of a shared approach. The group should produce a feasibility assessment with clear findings and recommended next steps, whether or not a shared approach proves viable. We plan to continue this discussion at a rare disease manufacturing session at the Gene4Neuro 2027 meeting in Madrid (1–3 June 2027).

## Declarations

### Ethics statement

The roundtable ran as a participatory professional convening, not a formal research study. Participation was voluntary, attendees knew the sessions were recorded for note-taking, speakers approved the quotes we use, and we report remarks by broad role only.

## Acknowledgments

We thank the National Institute for Innovation in Manufacturing Biopharmaceuticals and Equipment Junction, Inc. for sponsoring Biomanufacturing NEXT, and Santa Clara University’s Healthcare Innovation and Design Program for hosting it. We are also grateful for the contributions of participants in the roundtable, whose insights shaped the recommendations in this paper: Taby Ahsan, City of Hope; Carline Au, East Bay Economic Development Alliance; Sue Behrens, SB Executive Consulting; David Bengford, Walking Fish Therapeutics; Trish Benton, Cell Culture Biosolutions; Nate Beyor, Boston Consulting Group; Angelo Cardoso, City of Hope; Gopal Chotani; James DeKloe, Solano Community College; Salvatore DeSena, NX Development Corp; Mark Donahoe, Genentech; Michael Dzuricky, Isolere Bio; Horacio Enriquez; Alex Felt, Invert; Perumal Gandhi, Perfect Day; Amita Goel, Celltheon; Anurag Goel, Celltheon; Sibylle Hauser, Global Bridge; Nathan Ihle, Bolt Biotherapeutics; Gurdyal Kalsi, Asklepion Pharmaceuticals; Claire Komives, Equipment Junction; Matt Kremer, Univercells Technologies; Philip Lee, GeneFab; Samuel Levin; Roger Lias, Kymanox; Chris Lorenz, Mahzi Therapeutics; Raghu Malapaka, BioCentriq; Sunil Maulik, AZCA; Michael Miller; Lan Nguyen, WuXi Biologics; Martin Permin, Invert; Joseph Ryan, Solano Community College; Rahul Singhvi, Resilience; Geoffrey Stephens, AiCella; Sunil Sukumaran, Perfect Day; David Summa, Genoa Ventures; Susan Szathmary, Open Biopharma Training and Research Institute; Nimi Vashi, Deep Origin; and Lena Wu, NIIMBL.

